# Complete MHC Haplotypes Expand the Genomic Resource for Sooty Mangabey Immunogenetics

**DOI:** 10.64898/2026.12.05.771637

**Authors:** Chul-Woo Pyo, Alexander S. Thomas, Daniel E. Geraghty

**Affiliations:** Fred Hutchinson Cancer Center, Seattle, WA, United States; Scisco Genetics Inc., Seattle, WA, United States

## Abstract

The Caty_1.0 genome is a foundational resource for the immunobiology of the sooty mangabey (*Cercocebus atys*), a natural host of simian immunodeficiency virus (SIV) that generally avoids progressive immunodeficiency. We extend this resource with complete, haplotype-resolved sequences of the highly duplicated major histocompatibility complex (MHC). Three related animals, including FAK, the Caty_1.0 reference donor and a founder of a major colony lineage, yielded six independently assembled, gap-free MHC chromosomes (5.05–5.69 Mb) representing three distinct inherited haplotypes (P, T, and U). Genome-wide kinship analysis confirmed the pedigree; independently reconstructed transmitted haplotypes and read-based checks (one discordant consensus position in 31.7 Mb; no read-contradicted phase links) supported sequence accuracy and phase. The three haplotypes differed in class I A/G and B segment arrangements, DRB cassette number, and immune-gene content. Duplicated class I regions shared extended homologous sequence with rhesus and cynomolgus macaques despite different gene-copy arrangements. Relative to the two FAK chromosomes, 0.92 Mb (T) and 1.19 Mb (U) were collapsed into other copies or unassembled in the Caty_1.0 MHC scaffolds, and 9 of 19 class I coding genes on T and 12 of 23 on U lacked an intact, separately localized counterpart; most of the missing sequence was detectable in a subset of the original Illumina reads, reflecting the assembly methods then available rather than the sequencing itself. Building on Caty_1.0, current long-read sequencing allows complete, phased MHC chromosomes to be assembled from an animal’s own in silico–selected whole-genome reads, extending this reference toward studies of sooty mangabey immunity and SIV.

## Introduction

The major histocompatibility complex (MHC) is among the most polymorphic and structurally complex regions of the vertebrate genome, encoding molecules central to antigen presentation, immune recognition and inflammation (Horton et al. 2004; Trowsdale and Knight 2013). MHC class I and class II molecules determine the peptides presented to T cells, and class I variation also affects recognition by natural killer cell receptors (Parham 2005; Neefjes et al. 2011). Beyond allelic polymorphism, the MHC varies through gene duplication, copy-number change and structural rearrangement (Kulski et al. 2004; Horton et al. 2008), so understanding its variation requires the genomic context, linkage and copy number of each allele on each chromosome (Daza-Vamenta et al. 2004; de Bakker et al. 2006).

This complexity is especially evident in nonhuman primates (Heijmans et al. 2020). The rhesus macaque MHC carries expanded class I gene families and extensive structural differences between haplotypes (Daza-Vamenta et al. 2004); a complete 5.2-Mb cynomolgus macaque haplotype resolved its duplicated class I complexes with long reads (Karl et al. 2023); and rhesus class II haplotypes vary in DRB copy number through the gain and loss of cassettes that each begin with a DRB6 pseudogene (de Groot et al. 2024). Complete great ape genomes show similar haplotype-specific differences in MHC gene content and organization (Yoo et al. 2025).

Such regions remain difficult to assemble. Short reads detect much nucleotide and structural variation (Mahmoud et al. 2019), but paralogous sequence identity, repeats and divergence between homologous chromosomes confound the placement of variants, so reference-based analyses can merge related gene copies and miss haplotype-specific structures (Ebbert et al. 2019). Long reads and newer assemblers have largely overcome these limits (Wenger et al. 2019; Cheng et al. 2021), including for complete MHC haplotypes (Mosbruger et al. 2025), but contiguity and estimated base accuracy do not by themselves show that gene copies and phase are correct. Independent assemblies from parents and offspring provide such a test through Mendelian inheritance (Jarvis et al. 2022).

The sooty mangabey (Cercocebus atys) is a natural host of simian immunodeficiency virus (SIV) that generally avoids the progressive immunodeficiency seen in HIV infection and in SIV-infected rhesus macaques (Silvestri et al. 2003; Chahroudi et al. 2012). Its MHC class I diversity has been characterized at the allele level: 121 full-length class I alleles and 22 Ceat-A and Ceat-B haplotype combinations were identified in a colony of 165 animals (Heimbruch et al. 2015), together with several class I gene duplications and a Ceat-B allele that restricts an SIV-specific cytotoxic T-cell epitope (Wang et al. 2015). The physical organization of the class I and class II gene complexes on individual chromosomes, however, has not been determined.

The sooty mangabey reference genome, Caty_1.0, was assembled mainly from approximately 180-fold Illumina coverage, with PacBio RS data used for gap filling and scaffolding (Palesch et al. 2018). It made genome-wide analyses possible but was not designed to represent the two MHC chromosomes separately, and its contig N50 of approximately 113 kb reflects the difficulty that duplicated regions posed for the technologies of the time. Its source animal, FAK, was a founding dam of a large matriline in the Yerkes research colony and carried an MHC haplotype common in that population (Palesch et al. 2018). Complete sequences of FAK’s own MHC chromosomes are therefore directly relevant to the colony, and they allow true differences between her two haplotypes to be separated from incomplete representation of duplicated genes in the reference.

Here we assembled six complete MHC chromosomes, two from each of three related sooty mangabeys including FAK, from in silico–selected PacBio HiFi whole-genome reads, and used familial transmission to test the concordance of shared haplotypes. The three distinct haplotypes reveal the gene content and structural organization of the class I and class II complexes, and comparison with Caty_1.0 and a subset of its original reads identifies which gene copies and structures cannot be inferred from the reference alone.

## Results

### 1. Six independently assembled MHC chromosomes establish a haplotype-resolved resource

To establish an improved extended-MHC resource for sooty mangabey studies, we reconstructed both MHC chromosomes from each of three related animals (FAK, FMQ and FLZ) using PacBio HiFi whole-genome sequencing reads. Our computational workflow selected MHC-associated reads in silico and assembled the two haplotypes separately using only each animal’s own data, producing six continuous, gap-free MHC sequences (Fig. 1A). The independent assembly of inherited copies in multiple family members offered an unusually direct way to evaluate sequence reproducibility and the reliability of gene-copy organization.

**Figure 1.**
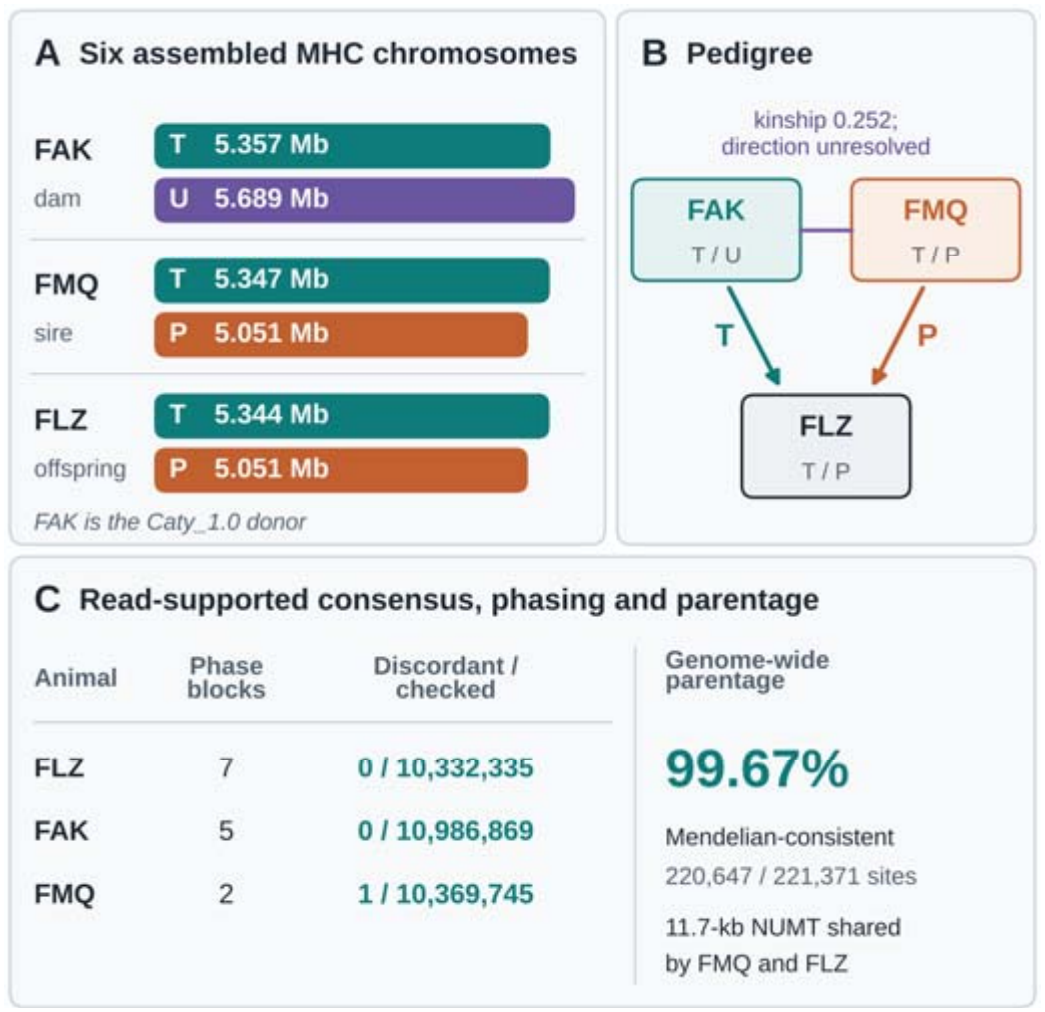
Six independently reconstructed extended MHC chromosomes and familial validation. (A) Two gap-free MHC sequences were assembled from each animal’s own PacBio HiFi whole-genome reads. The six assemblies correspond to three inherited haplotype classes: FAK (T, U), FMQ (T, P) and FLZ (T, P). Bars are proportional to chromosome length; labels show final lengths rounded to 0.001 Mb (Table 1). (B) Pedigree and MHC transmission. FAK contributed T and FMQ contributed P to FLZ. FAK and FMQ themselves show a parent–offspring relationship (kinship 0.252), but its generational direction is unresolved by the available genomic data. (C) Read-confirmed phase blocks and read-based consensus checks (discordant/checked columns, summed across both MHC assemblies of each animal; not assembly-alignment mismatch counts), summarized by animal. Values and definitions are given in Table 1 and Supplementary Table S2.

**Table 1.**
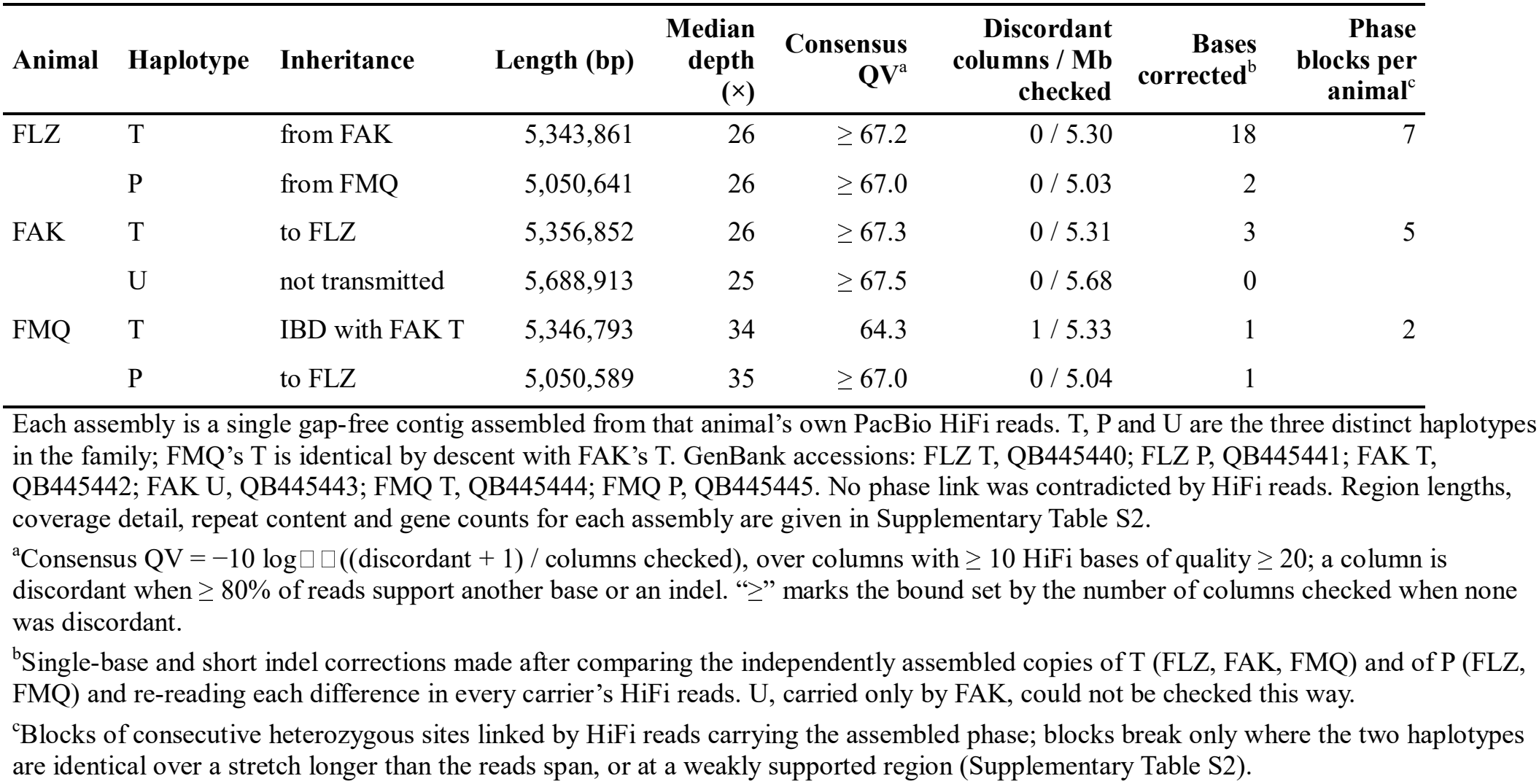
The six independently assembled MHC sequences.

The six extended MHC assemblies were each represented by a single contiguous sequence without gaps or unresolved bases (Table 1; GenBank QB445440– QB445445). The two FLZ assemblies measured 5,343,861 bp (T) and 5,050,641 bp (P), whereas FAK yielded 5,356,852 bp (T) and 5,688,913 bp (U), and FMQ yielded 5,346,793 bp (T) and 5,050,589 bp (P). Median HiFi read depths were 25–35×. Read-supported consensus quality values ranged from 64.3 to lower bounds of at least 67.0– 67.5, calculated according to the high-quality read-column discordance criterion defined in Table 1.

Comparison of the six independent assemblies identified three inherited haplotypes: FAK carried T/U, whereas both FMQ and FLZ carried T/P. Thus, T was reconstructed independently in three animals, P in two, and U in FAK alone (Fig. 1A; Table 1). The P, T and U chromosomes measured approximately 5.05, 5.35–5.36 and 5.69 Mb, respectively, with small differences in the independently reconstructed sequence endpoints among carriers. This distinction between six assemblies and three haplotype classes permits evaluation of the reproducibility of inherited sequences while retaining haplotype-specific information about gene content and structure.

Table 1 also documents the technical evidence underlying this resource. Each assembly contained zero unresolved bases and one contig; there were no read-contradicted phase links among the heterozygous sites assessed. Read-confirmed phase blocks numbered seven in FLZ, five in FAK and two in FMQ, with per-haplotype phase-block N50 values of 1.52–3.67 Mb (Supplementary Table S2). Read-based consensus checking identified zero discordant columns in five assemblies and one in FMQ T; the independently assembled shared haplotypes additionally enabled trio-based correction of a small number of bases. The chromosome-scale sequences therefore provide an extended genomic resource whose continuity, phase and base accuracy are supported by complementary, but not interchangeable, measures.

### 2. Genome-wide kinship confirms pedigree and validates independently assembled inherited MHC haplotypes

Markers outside the MHC confirmed the recorded pedigree (Fig. 1B,C; Supplementary Methods). Across 43.3 Mb callable in all three animals, 220,647 of 221,371 variable sites (99.67%) were consistent with FLZ inheriting one allele from FAK and one from FMQ, and KING-robust kinship coefficients were 0.284 for FAK–FLZ, 0.313 for FMQ–FLZ and 0.252 for FAK–FMQ (Manichaikul et al. 2010). FAK and FMQ are therefore first-degree relatives. Only two of 488 windows lacked shared inheritance, against about 122 expected for full siblings, which indicates a parent–offspring relationship, although the data do not show which of the two belongs to the older generation. Consistent with this mating, FLZ had reduced heterozygosity (2.06 heterozygous sites per kb, compared with 2.61 in FAK and 2.54 in FMQ), and 27% of its informative windows were autozygous. An approximately 11.7-kb nuclear mitochondrial insertion shared by FMQ and FLZ but absent from FAK provided an independent paternal marker.

These relationships matched the MHC inheritance assignments: FLZ inherited T from FAK and P from FMQ, and FMQ also carried T, identical by descent (Fig. 1A). The three resulting comparisons of independently assembled copies of the same chromosome (FLZ T with FAK T and with FMQ T, and FLZ P with FMQ P) led to 25 base corrections, 18 of them in FLZ T (Table 1). In the final assemblies, read-based consensus checks found one discordant column among 31.7 million checked (in FMQ T), and no assessed phase link was contradicted by the reads (Fig. 1C; Table 1).

### 3. Complete MHC haplotypes reveal structural and gene-content diversity

#### 3.1. Structural variation across the extended MHC

The value of complete MHC sequence information is illustrated by the differences among the three distinct familial haplotypes. Although the broad class I, class III, and class II organization was conserved, P, T and U differed markedly in length, local sequence divergence, and the arrangement of duplicated immune genes (Fig. 2). These differences define allele and gene-copy relationships that are difficult to determine from fragmented reference sequence or allele typing alone.

**Figure 2.**
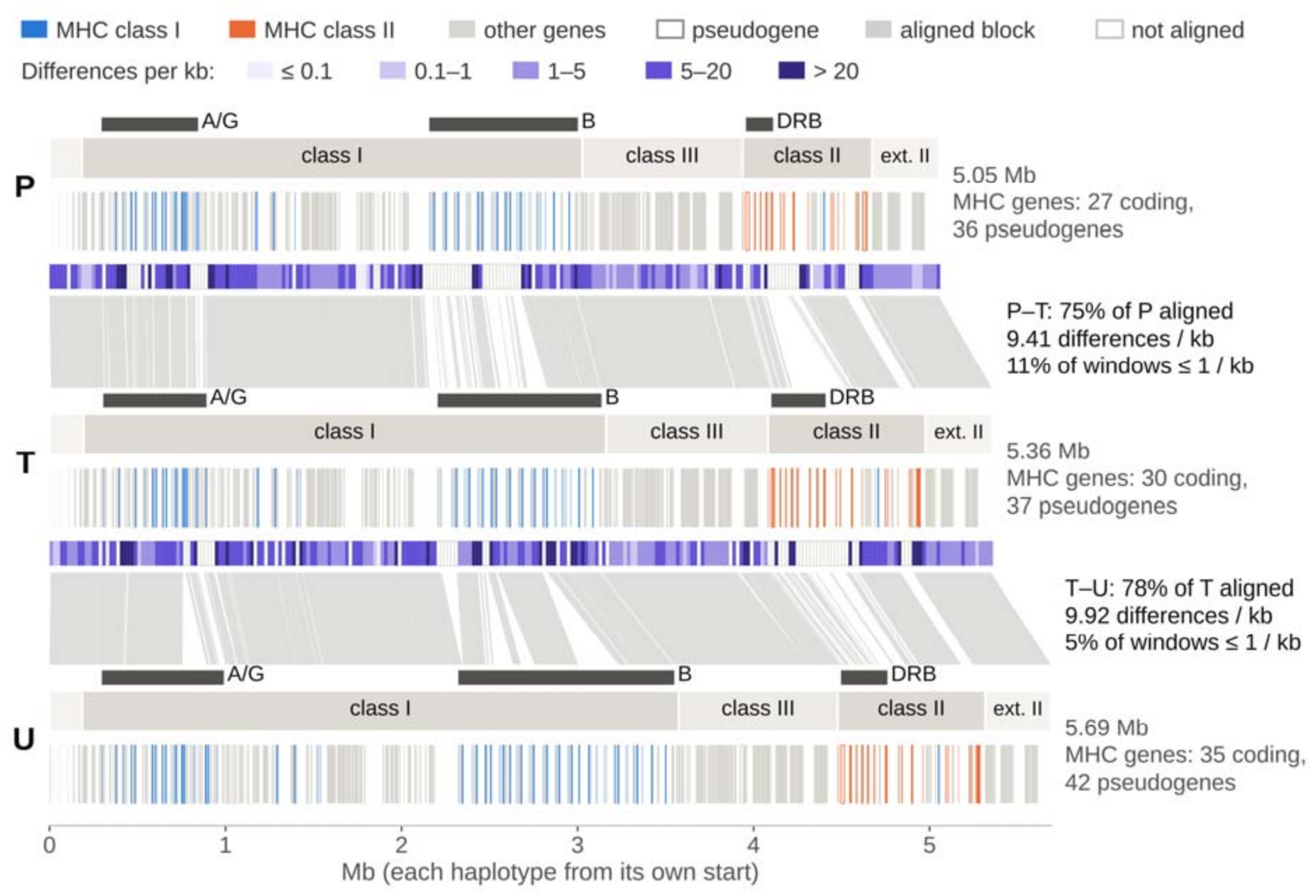
The three distinct MHC haplotypes of the sooty mangabey family. P (FMQ hap2; transmitted to FLZ), T (FAK hap1; transmitted to FLZ and also carried by FMQ), and U (FAK hap2; not transmitted) are each drawn from their own coordinate zero. Regional bars show extended class I, class I, class III, class II and extended class II; dark bars mark the A/G, B and DRB complexes. Gene tracks denote class I (blue), class II (orange), other genes (grey), and pseudogenes (hollow outlines). Grey ribbons connect aligned sequence blocks. Purple tracks show differences per kb in 20-kb windows of the upper haplotype in each comparison; hollow windows are not aligned. Coding-gene and pseudogene counts at right refer only to MHC class I and II loci.

P, T and U spanned approximately 5.05, 5.36 and 5.69 Mb, respectively. In pairwise comparisons, 75% of P aligned to T, and 78% of T aligned to U. Divergence within the aligned portions averaged 9.41 differences per kb for P–T and 9.92 per kb for T–U. Only 11% of P–T windows and 5% of T–U windows contained one or fewer differences per kb, indicating that sequence divergence was broadly distributed rather than confined to isolated intervals.

Differences in gene content and regional organization were particularly evident in the duplicated class I and DRB complexes, whereas the class III region was more conserved in overall size and organization. P, T and U contained 27, 30 and 35 curated coding MHC class I and class II genes, respectively, and 36, 37 and 42 pseudogenes (Table 2). Their broader MHC organization was consistent with available human, rhesus macaque and cynomolgus macaque references (Schneider et al. 2017; Warren et al. 2020; Karl et al. 2023), but the complete haplotypes exposed substantial differences in the number, placement and linkage of individual immune-gene copies. These observations motivate the detailed class I and DRB comparisons below.

**Table 2.**
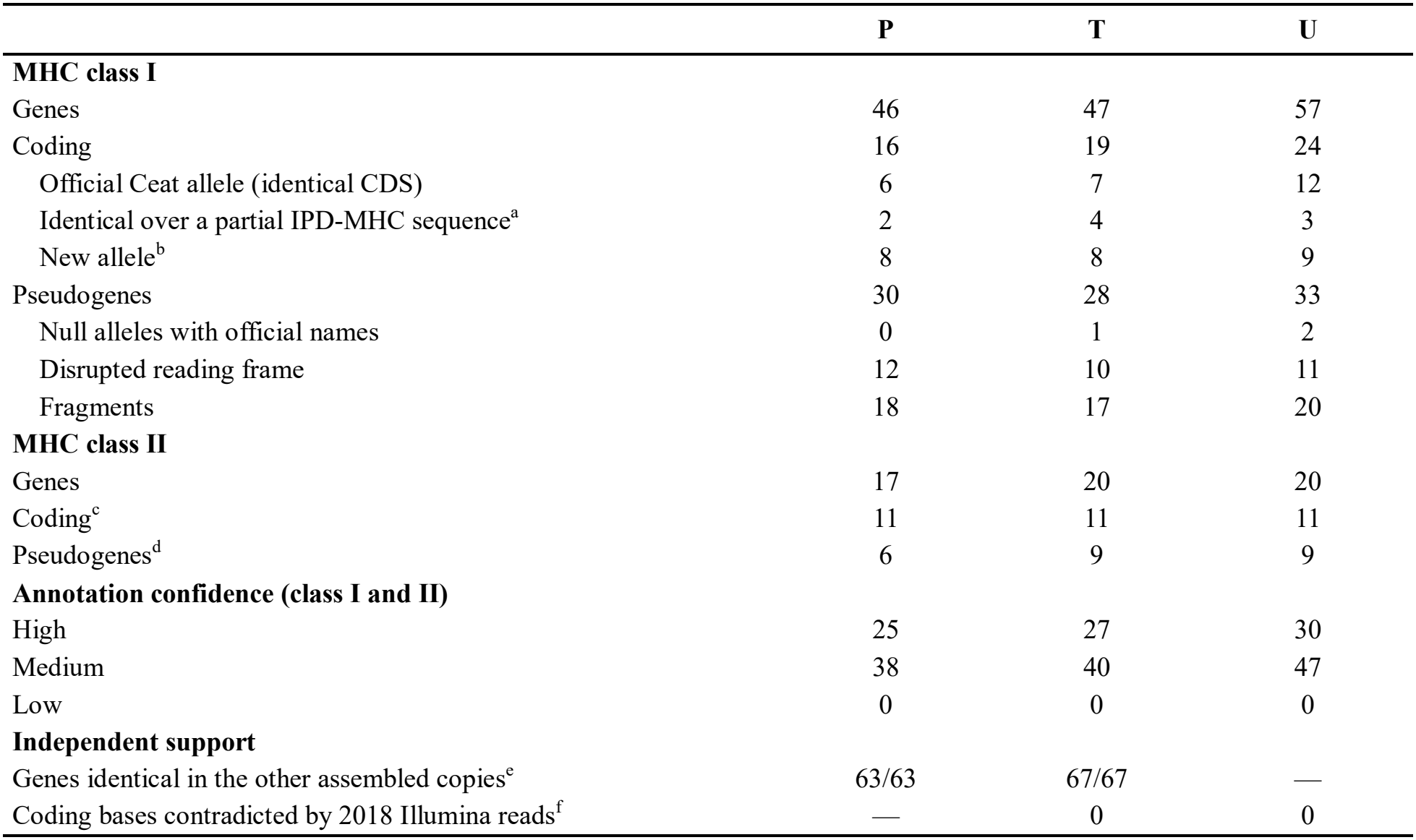
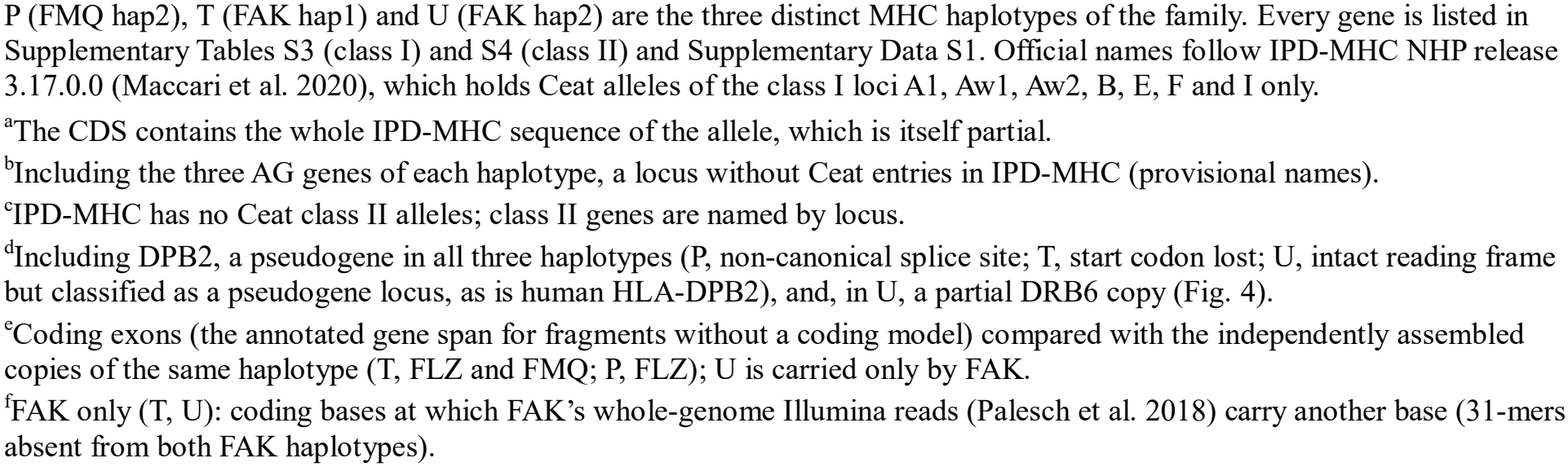
Curated MHC class I and class II genes of the three distinct haplotypes.

Every MHC class I and class II gene was curated exon by exon against IPD-MHC alleles and checked against the HiFi reads, the independently assembled copies of the same haplotype and FAK’s 2018 Illumina reads; all curated genes of T (67 of 67) and P (63 of 63) were identical among their independent copies (Table 2; Supplementary Tables S3 and S4). The haplotypes differed in class I, where U carried 24 coding genes, T 19 and P 16, mainly through additional B genes. All three carried the same 11 coding class II genes (DRA, DRB1, DRB*W049, DQA1, DQB1, DOB, DMB, DMA, DOA, DPA1 and DPB1) and differed only in class II pseudogenes. DPB2 was a pseudogene in all three haplotypes: P has a non-canonical splice site, T has lost the start codon, and U, although its reading frame is intact, was classified as a pseudogene locus, as is human HLA-DPB2. Of the coding class I genes, 6 (P), 7 (T) and 12 (U) had a CDS identical to an official Ceat allele, and 16 were new alleles of loci with Ceat nomenclature (11 B, four E and one F). All 33 coding class II genes were new alleles, 96.3–99.6% identical to their closest macaque alleles, because IPD-MHC holds no Ceat class II alleles (Supplementary Table S6; Supplementary Data S2).

#### 3.2. Haplotype-specific organization of MHC class I genes

The three distinct sooty haplotypes differed substantially in the size and organization of the duplicated class I A/G and B complexes (Fig. 3), which are expanded in Old World monkeys relative to humans (Daza-Vamenta et al. 2004; Otting et al. 2005). Both regions contained numerous class I coding-gene and pseudogene annotations, but their copy numbers and local gene order differed among P, T, and U. These differences were not limited to the chromosomes transmitted to FLZ: the untransmitted FAK U haplotype contributed additional structural diversity within the family.

**Figure 3.**
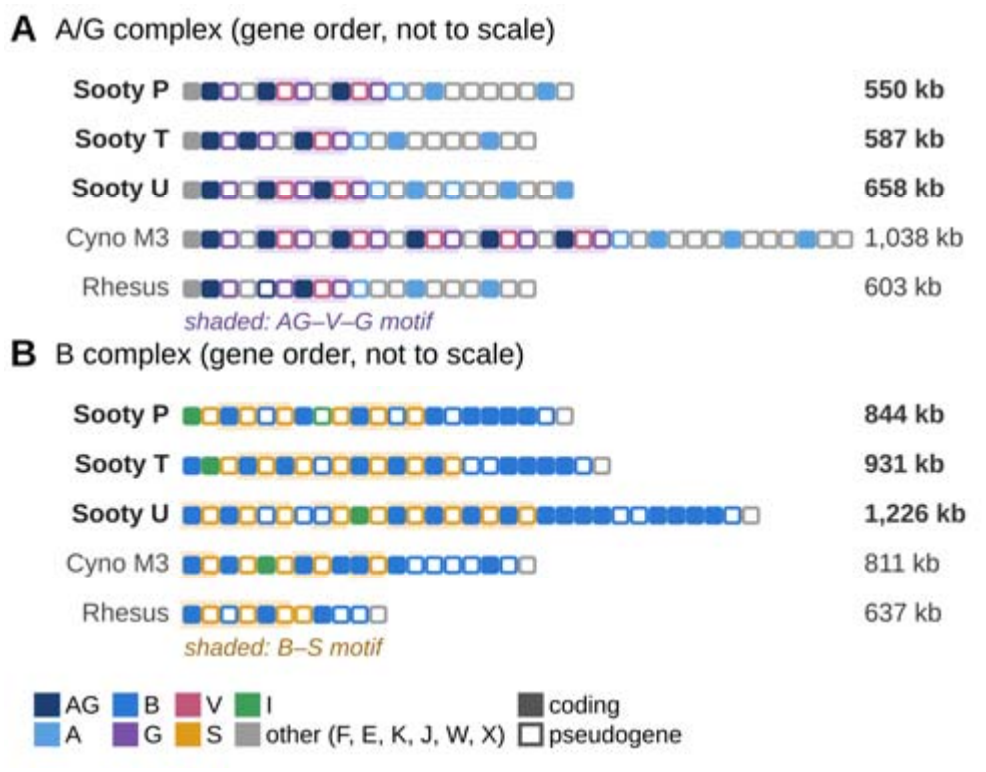
Gene order in the MHC class I A/G and B complexes of sooty mangabey and macaque haplotypes. (A) A/G and (B) B complexes of sooty mangabey haplotypes P, T and U, cynomolgus macaque M3 and rhesus macaque Mmul_10. Each square is one annotated class I gene or pseudogene model, in genomic order and not to scale; color gives the gene family (AG, A, B, G, V, S and I; grey, the other loci F, E, K, J, W and X), and filled and open squares are predicted coding genes and pseudogenes, respectively. Shading marks the AG–V–G gene-order motif in A and adjacent B–S pairs in B. Complex lengths are given at right. Complex boundaries and gene models are listed in Supplementary Table S1A and S1H; candidate repeated segments are given in Supplementary Table S1D.

The A/G complexes spanned 549,517 bp (P), 587,089 bp (T), and 658,016 bp (U), while the B complexes measured 843,903 bp, 930,594 bp, and 1,226,312 bp, respectively (Fig. 3; Supplementary Table S1). Thus, the U haplotype exceeded P by approximately 108 kb in A/G and 382 kb in B, a combined difference of approximately 491 kb across these two duplicated regions. The A/G blocks each contained three annotated AG-family gene copies but differed in their accompanying A-family, V-, G-, W- and other pseudogene arrangements. In particular, the consecutive AG–V–G gene-order motif occurred twice in P, once in T, and twice in U. These are annotation-based structural patterns rather than independently established DNA duplicon boundaries.

The B-region expansion was accompanied by substantial differences in gene content and repeated local organization. On the basis of the existing gene annotations, the P, T and U B complexes contained 12, 14 and 20 B-family gene or pseudogene models, respectively, including B17- and B19-related entries. The adjacent B–S gene-order motif occurred four times in P, six times in T, and eight times in U. The larger U complex therefore contains additional B-related copies and recurrent arrangements, rather than simply a uniformly expanded intergenic region. Corresponding B17/B19-related terminal segments and the adjacent MICA/MICB interval provide useful anchors for tracing these differences. The additional copies remain predicted annotations; their transcriptional activity and exact paralog relationships have not been independently established.

To place these differences in an evolutionary context, we compared gene order in the three sooty haplotypes with the complete cynomolgus M3 MHC (OP204634.1) and rhesus macaque Mmul_10 (Warren et al. 2020) (Fig. 3), and their sequence with the original BAC-derived rhesus class I sequences of Daza-Vamenta et al. (2004). For the rhesus comparison we used two contiguous genomic sequences from the original BAC assemblies: the haplotype 2 A/G segment (Hap2_contig1, 839,238 bp) and the haplotype 1 B segment (Hap1_contig3, 1,429,802 bp). Neither contained an unresolved base. The rhesus Mamu-A1/A2 genes reside in a separate 189,655-bp H2 contig 2.

These sequences differed by three and six edit operations, respectively, from our independent reconstructions using the published BAC tiling path. The A/G and B paths comprised seven and eleven overlapping BACs, with terminal overlaps independently checked for sequence consistency; the previously ambiguous 23M02–297I07 B-region join was supported by an exact 43,252-bp overlap. Because the rhesus A/G and B segments derive from different haplotypes and include flanking sequence, their lengths should not be compared directly with the boundaries of the modern annotated complexes (Supplementary Table S1).

Independent direct-repeat scans of the sooty chromosomes identified high-similarity candidate segments measuring up to 29.4 kb in P A/G, 52.8 kb in T A/G and 50.2 kb in U A/G, and up to 28.0, 51.7 and 31.8 kb in their respective B regions. The corresponding rhesus BAC-derived genomic segments also contained candidate direct-repeat pairs, including 73.8 kb in A/G and 28.9 kb in B, whereas cynomolgus M3 included a nonoverlapping A/G candidate pair spanning approximately 72.3 kb. These intervals were identified using exact 31-mer anchors and scored by global edit similarity; their boundaries remain exploratory rather than finalized segmental-duplication limits (Supplementary Table S1D).

Comparisons of duplicated sooty segments with the BAC-derived rhesus sequences further supported shared extended sequence content. For example, a 52.8-kb candidate from T A/G had approximately 43.1 kb of anchor-supported similarity to rhesus A/G (global edit similarity 0.960), while a 51.7-kb T B candidate had approximately 50.9 kb of matched sequence in rhesus B (global edit similarity 0.949). A 50.2-kb U A/G candidate likewise matched up to 49.7 kb in rhesus A/G (global edit similarity 0.955). These values were computed on the BAC-tiling reconstructions, which differ from the contiguous rhesus sequences by three and six edits, respectively. Multiple candidate copies had homologous matches in cynomolgus M3. Together, these findings support the presence of related duplicated-sequence content across sooty mangabeys and macaques but do not establish the ancestral timing of individual duplication events or one-to-one orthology among expanded paralogs.

#### 3.3. Expansion and rearrangement of the MHC class II DRB complex

The most prominent difference in class II organization involved the DR region (Fig. 4; Supplementary Table S5). Measured from DRA to DQA1, as defined by de Groot et al. (2024), the region spanned 390.7 kb in T and 349.7 kb in U but only 219.2 kb in P, and it contained eight, eight and five DRB genes, respectively, counting DRB9 and DRB6. Despite these differences in size and gene number, each haplotype carried exactly two functional DRB genes; the additional sequence in T and U consisted of pseudogene-bearing segments.

**Figure 4.**
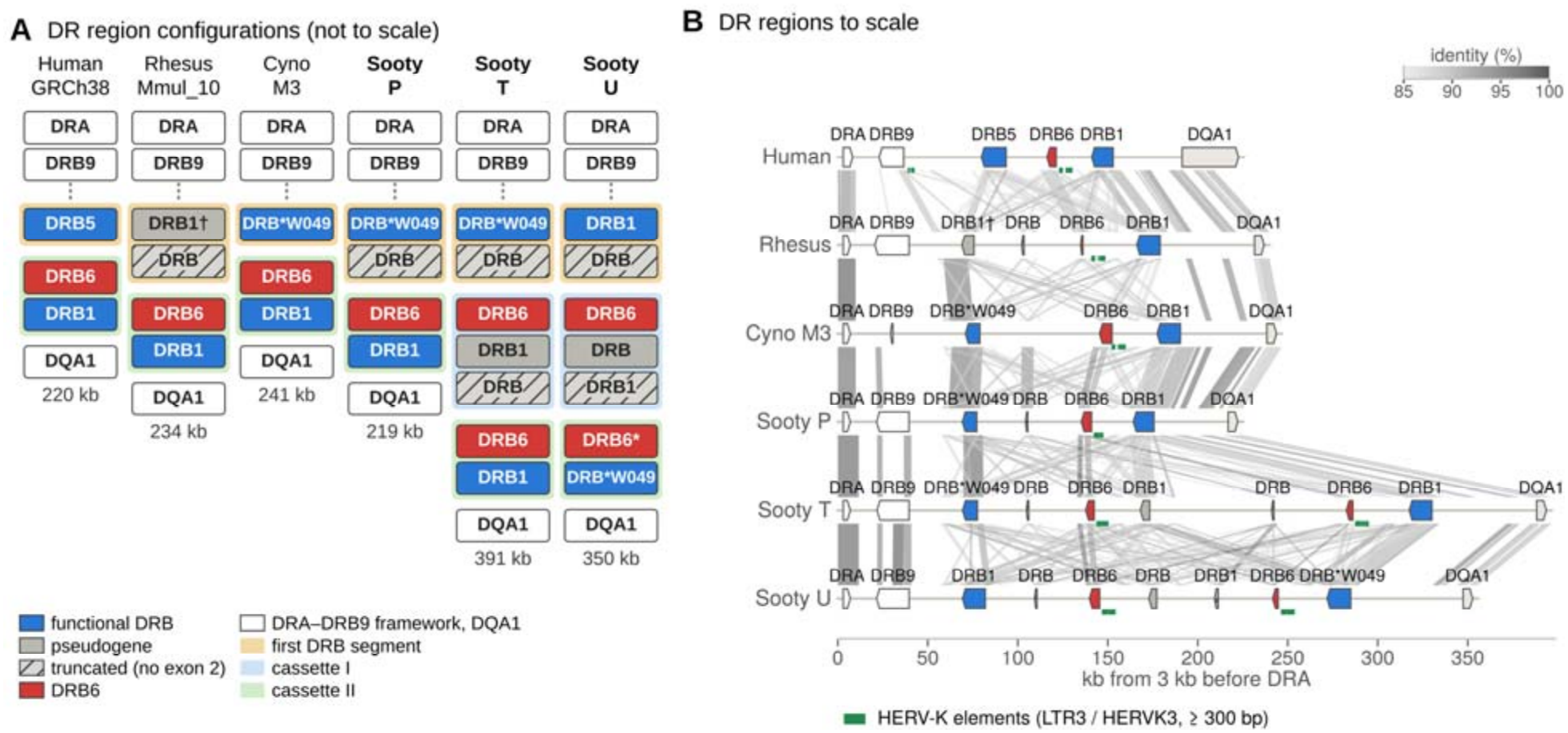
Organization of the DR region in the sooty mangabey MHC haplotypes. The DR region (DRA to DQA1) of haplotypes P, T and U is compared with human GRCh38 (DR51 haplotype), rhesus Mmul_10 and cynomolgus M3 (Methods). (A) Region configurations, not to scale. Each haplotype comprises the DRA–DRB9 framework, a non-coding spacer (dotted), a first DRB segment and one or two cassettes beginning with DRB6 (types I and II; de Groot et al. 2024). Blue, functional DRB genes; grey, pseudogenes; hatched, truncated genes (no exon 2); red, DRB6; white, DRA–DRB9 framework and DQA1. Lengths are those of the DR region. *Partial DRB6 copy (exons 1–3). †The first DRB1 of rhesus Mmul_10 is complete except for a 2-bp insertion in exon 2 that no IPD-MHC allele carries; it is shown as a pseudogene, as annotated, but the insertion may be an assembly error. (B) DR regions to scale, in kb from 3 kb before DRA; arrow points give the strand. Grey bands connect blastn matches of at least 85% identity over at least 1 kb between neighbouring tracks (darker, higher identity); bands consisting of more than 50% interspersed repeats on either side are omitted (358 of 732 shown). Green ticks, HERV-K elements (RepeatMasker LTR3 and HERVK3, ≥300 bp). The DRB6 copies and a neighbour-joining tree of DRB exon 2 sequences are shown in Supplementary Fig. S1.

All three haplotypes shared the DR organization described for rhesus macaques, in which a conserved DRA–DRB9 framework is followed by a variable series of segments, each cassette beginning with a DRB6 copy (Doxiadis et al. 2013; de Groot et al. 2024) (Fig. 4A,B). In P, a non-coding spacer and a first DRB segment (DRB*W049 and a truncated DRB pseudogene lacking exon 2) were followed by a single type II cassette (DRB6 and DRB1); apart from the truncated pseudogene, this layout matches the cynomolgus M3 haplotype (Karl et al. 2023). T and U each carried an additional type I cassette, consisting of DRB6, one complete and one truncated DRB pseudogene, ahead of the type II cassette. In U, the two functional genes occupied the opposite positions: DRB1 lay in the first segment and DRB*W049 ended the type II cassette. The DRB6 copy that opens this U cassette is partial (exons 1–3, with only the first 173 bp of exon 2); it had been annotated as a non-MHC pseudogene (LOC105576722) and was added to the curated annotation. Sequence similarity of at least 85% over at least 1 kb connected the first segments and cassettes of neighbouring haplotypes and of the macaque references (Fig. 4B).

Every DRB6 copy in the sooty mangabey and macaque haplotypes carried the same two retroviral insertions (Supplementary Fig. S1A). Exon 1 lay 13–21 kb upstream of exon 2, and intron 1 contained a complete HERV-K provirus of 5.7–8.0 kb (LTR3– HERVK3-int–LTR3) ending about 1.5 kb before exon 2, corresponding to the betaretrovirus-like insertion first described in human DRB6 (Mayer et al. 1993) and also present in rhesus DRB6 (de Groot et al. 2024). A cluster of ERV1 elements (LTR12, HERV9, HERV30 and HERVIP10, with LTR14AB1 fragments) lay 16–24 kb downstream of exon 2 in every copy, including the partial DRB6 of U, at the position of the 3′-flanking LTR described by de Groot et al. (2024). Human DRB6 had no exon 1, consistent with the replacement of its original first exon by an exon that arose in the retroviral LTR (Mayer et al. 1993).

The framework gene DRB9 was more complete than previously described. de Groot et al. (2024) described DRB9 as a truncated segment consisting of exon 2 and its flanking introns, but in all five macaque and sooty mangabey haplotypes DRB-like exons 1–5 were present in normal order (94–100% identical to the corresponding DRB exons); only human DRB9 had exons 1 and 2 alone. In a neighbour-joining tree of DRB exon 2 sequences (Supplementary Fig. S1B), DRB9 and DRB6 each formed a single clade comprising the human, macaque and sooty mangabey copies (bootstrap support 100% and 99%). The functional DRB genes and their pseudogene relatives intermingled across species, as expected for trans-species MHC lineages, and their closest IPD-MHC exon 2 sequences belonged to the DRB1*03, DRB1*04, DRB1*10, DRB5 and DRB*W lineages (Supplementary Fig. S1B). Because IPD-MHC holds no Ceat class II alleles, the sooty mangabey names DRB1 and DRB*W049 were taken from the projected annotation and do not always match the closest IPD-MHC lineage (for example, the closest exon 2 to T DRB1 is Mafa-DRB*W054 and that to T DRB*W049 is Mafa-DRB*W072); they should be regarded as provisional until official Ceat class II names are assigned.

Because T and P were each assembled independently in more than one animal, the inheritance of the DR configurations could be followed directly in the family. The two-cassette T configuration was present in FAK, FMQ and FLZ, the single-cassette P configuration in FMQ and FLZ, and the U configuration, with its exchanged functional genes, only in FAK. All curated MHC genes, including every DR gene, were identical among the independently assembled copies of T and of P (Table 2). FLZ therefore carries two DR regions, of 390.7 and 219.2 kb, that differ by an entire cassette but each encode two functional DRB genes.

### 4. Comparison with Caty_1.0 identifies incompletely represented MHC information

We next asked how much of this information could be recovered from Caty_1.0, which was generated from the same animal, FAK (Palesch et al. 2018). Because Caty_1.0 is a haploid representation of a diploid genome, sequence represented only by the other maternal allele is expected and was not scored as an error. Caty_1.0 was analyzed as deposited, together with a previously extracted subset of its MHC-matching Illumina reads (Fig. 5; Supplementary Figs. S2–S4; Supplementary Methods).

**Figure 5.**
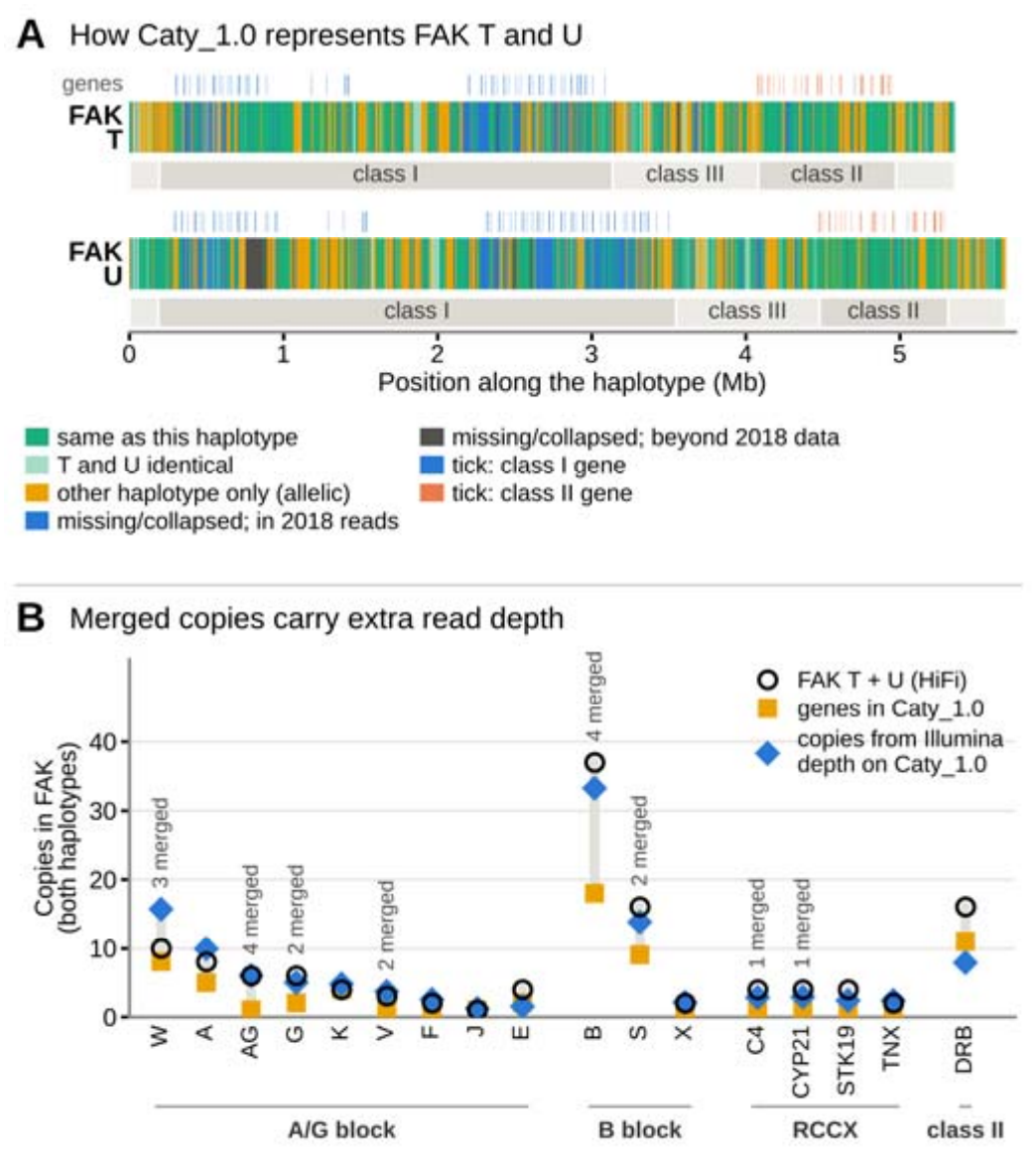
Caty_1.0 representation of FAK T and U and information in the original Illumina data. (A) Each maternal chromosome in 1-kb steps, classified by how Caty_1.0 represents it: as the same haplotype, as sequence identical in T and U, only as the other maternal allele (an allelic difference, expected in a haploid reference), or not separately, because the sequence is missing or collapsed into another copy. Missing or collapsed sequence is divided by whether copy-specific 31-mers were found in the sampled 2018 Illumina reads (Supplementary Fig. S3D). Ticks mark MHC class I (blue) and class II (orange) genes, and bars show the extended class I, class I, class III, class II and extended class II regions; category totals are given in Supplementary Table S7. (B) Gene copies per family in FAK T and U (HiFi), in Caty_1.0, and estimated from FAK’s Illumina read depth on Caty_1.0; families whose copies are merged in Caty_1.0 carry extra read depth.

#### 4.1. Representation and contiguity of the two maternal haplotypes

The MHC-matching sequence of Caty_1.0 occupied parts of 40 scaffolds (approximately 6.07 Mb), with 576 contigs separated by 536 gaps and a contig N50 of approximately 30 kb, whereas T and U were each a single gap-free sequence. Base accuracy estimated from FAK’s k-mers was QV 26 for these scaffolds, against QV 36 (Illumina k-mers) and 45 (HiFi k-mers) for T and U; these estimates are not equivalent to the consensus QVs in Table 1. Of the 536 scaffold joins, 464 (86.6%) agreed with at least one maternal chromosome, 30 kept the order but shortened the intervening sequence, 33 were wrong in order, orientation or distance, and nine could not be assessed because of repeats. Overall, Caty_1.0 represented 83% of T and 79% of U (Fig. 5A; Supplementary Table S7). About 1.66 Mb of each haplotype was present only as the other maternal allele, and 0.92 Mb of T and 1.19 Mb of U were collapsed into other copies or not assembled in the MHC scaffolds.

#### 4.2. Incomplete representation of duplicated immune genes

These deficits fell disproportionately in duplicated immune regions. When allelic counterparts were counted as one locus, Caty_1.0 retained a separately identifiable copy for only 16 of 58 MHC class I loci and 10 of 20 class II loci (Supplementary Fig. S2), and nine of 19 predicted coding class I genes on T and 12 of 23 on U lacked an intact counterpart. C4A, C4B and CYP21A2 of the RCCX module (Blanchong et al. 2000) were affected on both haplotypes and MICA/MICB on U, but no predicted coding class II gene was. Read depth over single Caty_1.0 loci indicated collapsed paralogous copies in the class I and RCCX complexes (Fig. 5B), and the A/G, B, RCCX and DRB complexes were split across six, twelve, two and five scaffolds (Supplementary Fig. S2). These are sequence-based predictions, not measurements of expression or function.

#### 4.3. Evidence present in the original Illumina sequencing subset

Most of the missing sequence was present in the original data. In MHC-matched reads from three 509-bp-insert Illumina libraries, copy-specific 31-mers (at least 90% of the informative 31-mers of a region) supported 856 kb of the 920-kb deficit on T (93%) and 964 kb of the 1,191-kb deficit on U (81%) (Supplementary Fig. S3D); this concerns the sampled subset and does not show absence from the full dataset. These libraries could not, however, have recovered phase: even if every eligible pair of nearby variants were linked, fragment pairs (reach about 400 bp) and jumping pairs (up to about 8 kb) would give phase segments with N50 values of about 7 kb and 331 kb, compared with the single 5.36-Mb HiFi sequence of T (Supplementary Fig. S3E).

### 5. Haplotype-resolved DNA methylation across the extended MHC

HiFi reads also carry CpG methylation (Ni et al. 2023), which we assigned to the two FLZ haplotypes and summarized over promoters (1 kb upstream to 0.5 kb downstream of the transcription start site). Promoter methylation was low in predicted coding genes and high in pseudogenes (Fig. 6): medians were 0.14 (IQR, 0.12–0.23) for 36 class I coding genes and 0.66 (IQR, 0.28–0.75) for 57 class I pseudogenes, and 0.34 (IQR, 0.28–0.46) for 22 class II coding genes and 0.80 (IQR, 0.78–0.83) for 16 class II pseudogenes. The distinction was not absolute: some B-region pseudogenes had low promoter methylation, and the coding class II genes DOB and DQA1 had intermediate values. Matched promoters on the two haplotypes were broadly concordant, with three of 280 pairs differing by at least 0.30 (Supplementary Fig. S5A); further summaries and per-gene tracks are given in Supplementary Figs. S5–S7.

**Figure 6.**
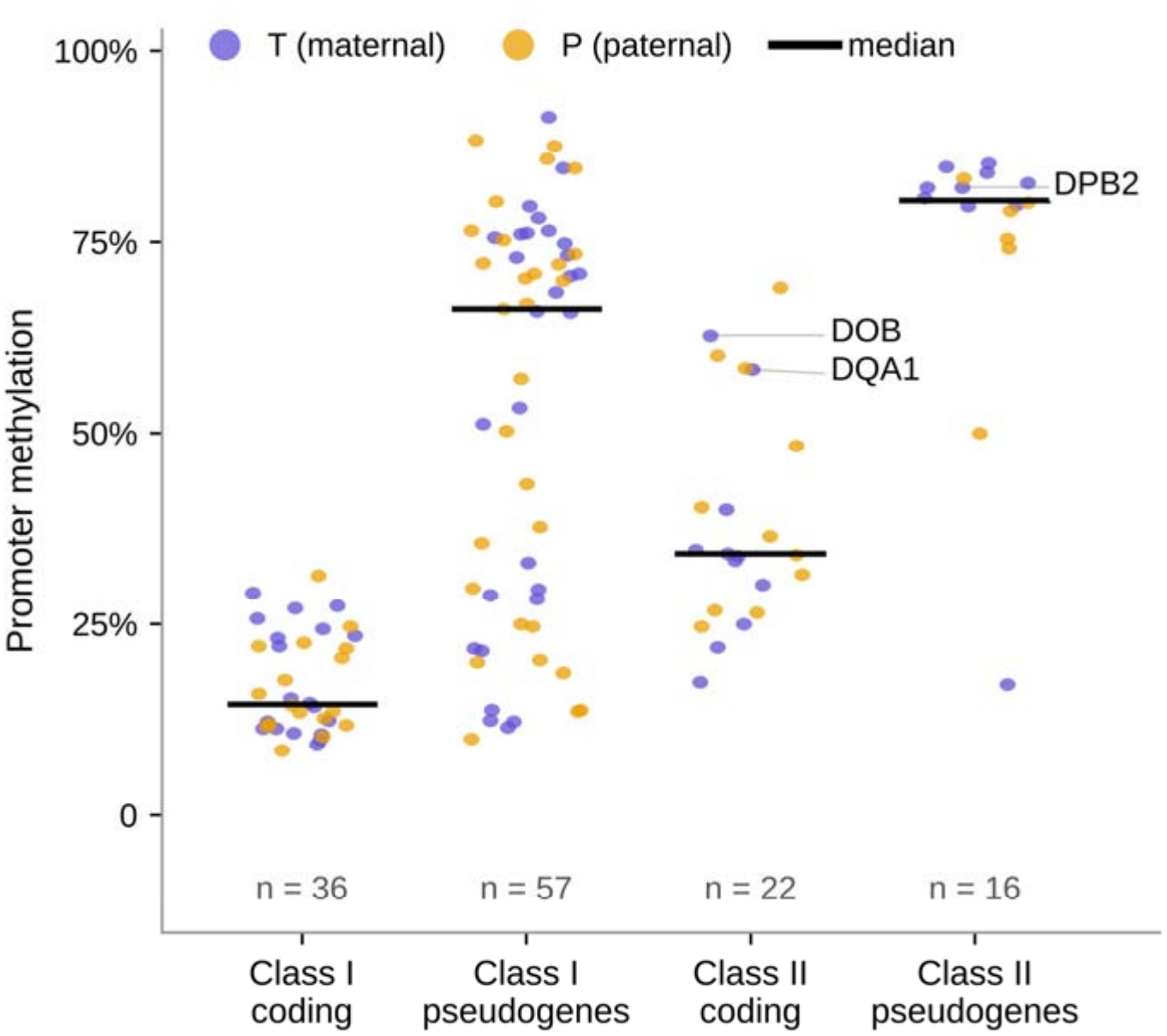
Promoter methylation of predicted protein-coding MHC genes and pseudogenes. Each dot represents one annotated gene on the maternal T (purple) or paternal P (orange) FLZ MHC haplotype; horizontal black bars indicate medians. Group sizes and medians are given in the text. DPB2, a pseudogene on all three haplotypes (Table 2; Supplementary Table S4), is labelled. Whole-blood methylation measurements are descriptive and do not independently establish transcriptional activity or functional status.

## Discussion

The principal contribution of this study is an expanded, chromosome-resolved MHC genomic resource for sooty mangabey research. Complete sequences of three distinct MHC haplotypes, including both chromosomes of the animal used to generate Caty_1.0, establish the identity, physical order, and linkage of immune-gene copies that cannot always be inferred from the earlier reference. Because FAK was a founding female of a large colony lineage and carried a commonly observed MHC haplotype (Palesch et al. 2018), these sequences have particular potential value for interpreting inherited MHC variants in related research animals. Establishing the precise distribution of these extended haplotypes across the wider colony will require genotyping additional individuals, but the new sequences provide the reference framework for such analyses.

The most prominent examples involved the class I A/G and B complexes and the class II DRB region, where substantially different chromosomal configurations were observed within a single heterozygous individual. The DRB comparisons further provided evidence for the evolutionary relationships among repeated gene modules, illustrating how complete sequence information can support biological hypotheses concerning the origin and diversification of complex immune loci. Every DRB6 copy in the sooty mangabey and macaque haplotypes carried both the intron 1 HERV-K provirus and the 3′ ERV1 cluster, so each cassette contains the repeat pair proposed as the substrate for recombination-driven cassette reshuffling in rhesus macaques (de Groot et al. 2024). The T and U configurations, which differ from P by an entire type I cassette, are consistent with this mechanism operating in the sooty mangabey lineage, although three haplotypes cannot identify the recombination events that produced them.

The direct comparison with Caty_1.0 clarifies why the new resource matters beyond greater sequence contiguity. Despite its substantial contribution to sooty mangabey genomics, the published reference distributes MHC-matching sequence among numerous contigs and does not consistently distinguish individual copies in expanded immune-gene families. After accounting for regions represented by the alternative FAK allele, approximately 0.92 Mb of T and 1.19 Mb of U were classified as collapsed or unassembled within the Caty_1.0 MHC scaffold portions. Separately identifiable class I gene copies, RCCX organization, and long-range class I and DRB architecture were particularly affected. Sequence evidence for much of the deficit could be detected in a subset of the original Illumina data, but this does not show that the historical libraries could have produced complete phased assemblies. Consequently, users of Caty_1.0 alone may miss or misassign biologically relevant duplicated genes and their genomic context. These limitations reflect the technical constraints of the earlier reference and should not be interpreted as a failure of the original study.

The six separate chromosome assemblies from three heterozygous animals also allow the reliability of the resource to be assessed. Each animal’s MHC sequences were recovered and assembled independently from its own HiFi whole-genome reads, and familial inheritance provided repeated reconstructions of the same T and P chromosomes. Genome-wide Mendelian consistency, close agreement in MHC sequence and gene organization, and the independent NUMT marker support the reliability of these assemblies. At the same time, residual short-indel uncertainty and the need for direct support across computational phase-block boundaries remain limitations when interpreting base-level perfection or uninterrupted chromosome-wide phase.

The phased assemblies also enabled methylation measurements to be assigned to individual gene copies within duplicated MHC regions, showing that most corresponding loci on the two haplotypes retain similar methylation states. Lower promoter methylation was generally associated with predicted coding genes relative to pseudogenes, consistent with the association between promoter methylation and transcriptional repression (Jones 2012), but the distinction was not absolute: some B-region pseudogenes showed similarly low values and the coding class II genes DOB and DQA1 showed intermediate values, indicating that local genomic context and gene-family identity also contribute to the observed patterns. Because these whole-blood measurements are descriptive, they do not independently establish transcriptional activity or functional status.

Sooty mangabeys are natural hosts of simian immunodeficiency virus (SIV) and generally tolerate persistent infection without developing the progressive immunodeficiency characteristic of pathogenic SIV infection in rhesus macaques (Silvestri et al. 2003; Chahroudi et al. 2012). This distinction has been associated with the avoidance of sustained immune activation despite substantial viral replication (Bosinger et al. 2009; Palesch et al. 2018). The availability of complete sooty mangabey MHC haplotypes provides an opportunity to consider whether differences in immune-gene content, sequence, or structural organization could contribute to this phenotype. Comparison with published rhesus and cynomolgus macaque MHC sequences (Daza-Vamenta et al. 2004; Karl et al. 2023) reveals extensive variation in duplicated class I genes and the DRB complex, but no obvious structural feature that uniquely distinguishes sooty mangabeys or suggests a direct explanation for SIV tolerance. Nevertheless, sequence variation affecting nonclassical class I molecules, NK-cell receptor interactions (Parham 2005), antigen presentation, or inflammatory regulation could potentially influence host responses to infection. Comparative analysis incorporating additional natural SIV hosts, particularly African green monkeys (Chahroudi et al. 2012; Warren et al. 2015), may help identify shared or independently evolved immunogenetic features associated with nonpathogenic infection. Although the present study does not establish a relationship between specific MHC variants and SIV disease outcomes, the complete haplotype sequences provide a framework for generating and evaluating such hypotheses.

Together, these findings provide an important expansion of the sooty mangabey genomic reference for immune research: three complete MHC haplotypes, independently assessed through familial transmission, reveal extensive gene-copy and structural diversity that is incompletely represented in Caty_1.0. The resulting sequences offer a defined genomic context for previously characterized MHC alleles and future studies of immune variation in an influential research colony. More broadly, the independent assembly of six complex MHC chromosome sequences demonstrates that in silico recovery from PacBio HiFi whole-genome data can generate reliable, chromosome-resolved resources for regions that remain challenging in conventional reference assemblies.

## Materials and Methods

### Kinship analysis and validation of inherited MHC haplotypes

#### Animals and sequencing

FAK (female), FMQ (male) and FLZ (offspring) were studied using PacBio HiFi whole-genome sequence reads. Genomic DNA from FAK, FMQ and FLZ (whole blood) was obtained from the Yerkes National Primate Research Center through D. L. Sodora. FAK was the individual used to generate the Caty_1.0 reference genome. Each animal was sequenced on three PacBio HiFi SMRT Cells. Independent sequence assemblies of the extended MHC were compared among the three samples; read selection, assembly, phasing and validation are described below (MHC read selection, assembly and phasing).

#### Kinship and inheritance

Relationships were estimated outside the MHC from each animal’s HiFi reads in 488 dispersed 100-kb windows of Caty_1.0, genotyped with samtools mpileup (Danecek et al. 2021). Mendelian compatibility, KING-robust kinship (Manichaikul et al. 2010), the genomic distribution of opposite homozygotes, heterozygosity and autozygous windows were assessed, and the mitochondrial genomes and a nuclear mitochondrial insertion were assembled with hifiasm (Cheng et al. 2021). Each FLZ MHC haplotype was compared with the independently assembled parental copy. Criteria are given in the Supplementary Methods.

#### MHC read selection, assembly and phasing

The MHC haplotypes of each animal were assembled from its own PacBio HiFi whole-genome reads with a custom Snakemake workflow (Mölder et al. 2021); reads from relatives were not used for MHC assembly or phasing. MHC reads were selected *in silico* with 260,253 probes tiled across the MHC of cynomolgus macaque M3 (Karl et al. 2023), rhesus macaque Mmul_10 (Warren et al. 2020), olive baboon Panubis1.0 (Batra et al. 2020) and Caty_1.0 (Palesch et al. 2018) and assembled with hifiasm v0.25.0 (Cheng et al. 2021), with the second haplotype reassembled from allele-binned reads and the read set extended iteratively. Contigs were ordered along M3, which contributed no sequence; the one remaining gap per animal was closed with the animal’s own reads, and every junction was spanned by at least three high-identity reads. No consensus polishing was applied. Links between neighbouring heterozygous sites were confirmed by at least two reads. After assembly, relatives’ reads were used only to review differences between independently assembled copies of T and P (25 corrections). Consensus QV was computed from all reads aligned back to both haplotypes (Table 1). Parameters are given in the Supplementary Methods.

#### Gene annotation

Protein-coding genes and pseudogenes were annotated on each haplotype by projecting the sooty mangabey RefSeq annotation (Palesch et al. 2018), the M3 haplotype (Karl et al. 2023) and human GENCODE gene models (Frankish et al. 2023). Every MHC class I and class II gene was then re-derived exon by exon from IPD-MHC alleles, checked against the HiFi reads, the independently assembled copies of the same haplotype and FAK’s Illumina reads, and assigned high or medium confidence (Supplementary Tables S3 and S4; Supplementary Data S1). Genes with a complete open reading frame covering at least 90% of the closest intact reference protein were classified as coding, and all others as pseudogenes. Gene and allele names follow de Groot et al. (2020); each predicted gene was compared with the Ceat alleles of IPD-MHC NHP release 3.17.0.0 (Maccari et al. 2020) and given an official allele name, matched to a partial sequence or reported as a new allele (Table 2; Supplementary Table S6; Supplementary Data S2). Classification and naming criteria are given in the Supplementary Methods.

#### Repeat annotation

Interspersed repeats were annotated with RepeatMasker 4.2.4 (Smit et al. 2013–2015; rmblast 2.17.1 engine, sensitive setting) using the Dfam 4.0 library for *Cercocebus atys* (Storer et al. 2021), and tandem repeats with Tandem Repeats Finder (Benson 1999) using parameters 2 7 7 80 10 50 500 (Supplementary Table S2).

#### Comparative MHC class I gene architecture

The A/G complex was defined from Ceat-F to the last class I gene of the region, and the B complex from its first class I gene to MICB, using the curated gene models (P, FMQ hap2; T, FAK hap1; U, FAK hap2) and the M3 (GenBank OP204634.1) and Mmul_10 gene models (Supplementary Table S1H); Figure 3 shows gene order from these models. The original rhesus class I sequences (Daza-Vamenta et al. 2004) were represented by two contiguous BAC-derived sequences from different haplotypes, Hap2_contig1 (839,238 bp; A/G) and Hap1_contig3 (1,429,802 bp; B); a separate 189,655-bp contig carries Mamu-A1/A2. Candidate direct repeats were identified from exact 31-mer anchor pairs filtered by global edit similarity and re-anchored on the deposited sequences (Supplementary Table S1D); cross-species matches were computed on preliminary versions of the sooty mangabey sequences. Duplication boundaries remain provisional. BAC reconstruction and scoring details are given in the Supplementary Methods.

#### DR region analysis

The DR region (3 kb before DRA to 3 kb after DQA1) of P, T and U was compared with human GRCh38 (Schneider et al. 2017), rhesus macaque Mmul_10 (Warren et al. 2020) and cynomolgus macaque M3 (Karl et al. 2023). DRB exons were placed with blastn (BLAST+ 2.17.1; Camacho et al. 2009) using one IPD-MHC allele per macaque DRB lineage, exon 2 was assigned to its closest IPD-MHC sequence with Biopython 1.88 (Cock et al. 2009), and genes were assigned to the framework, first DRB segment or cassettes as defined by de Groot et al. (2024). Neighbouring regions were compared with blastn (at least 85% identity over at least 1 kb). DRB exon 2 sequences were aligned with MAFFT v7.526 (Katoh and Standley 2013), and a neighbour-joining tree (Saitou and Nei 1987) of Kimura two-parameter distances (Kimura 1980) was assessed with 1,000 bootstrap replicates (Felsenstein 1985). Details are given in the Supplementary Methods.

#### Comparison with Caty_1.0

The Caty_1.0 assembly (GCF_000955945.1) was examined as deposited. Its MHC-matching contigs (parts of 40 scaffolds, approximately 6.07 Mb, split at N runs) were aligned jointly to FAK T and U with minimap2 (Li 2018), and each 1-kb step of T and U was classified as in Figure 5A; representation as the other maternal allele was not treated as an error. Copy-specific 31-mers absent from Caty_1.0 were sought in previously extracted MHC-matched Illumina reads from three 509-bp-insert fragment-pair runs (SRR1685395–SRR1685397), and gene models of at least 300 bp were aligned to the whole Caty_1.0 genome to test whether each retained a separately identifiable copy. The full historical Illumina dataset was not used, and the original PacBio RS data were not reassembled. Criteria are given in the Supplementary Methods.

#### Structural comparison of MHC haplotypes

Structural variation between the maternal and paternal FLZ MHC assemblies was identified with SyRI v1.8.2 (Goel et al. 2019) from an alignment of the paternal onto the maternal haplotype (minimap2 -ax asm5 --eqx), sorted and indexed with samtools v1.21 (Danecek et al. 2021), with default SyRI parameters. SNP and indel densities are given per kb of syntenic sequence outside highly diverged regions.

DNA methylation analysis

CpG methylation (5mC) was called from HiFi kinetics (jasmine v26.2.0). Blood-derived reads were aligned to both FLZ haplotypes together with minimap2, and calls from uniquely placed primary alignments (MAPQ ≥ 20) were assigned to their haplotype. Promoters (1 kb upstream to 0.5 kb downstream of the transcription start site) with at least three CpGs, each covered by five or more reads, were summarized by methylation fraction; matched promoters differing by at least 0.30 between haplotypes were reported as candidate haplotype-associated variation. Details are given in the Supplementary Methods.

#### Software availability

The Snakemake workflow and custom Python scripts used in this study, with configuration files listing all parameters, are available from the corresponding author upon reasonable request.

Software versions: Snakemake v8.27.1, hifiasm v0.25.0, minimap2 v2.30, samtools v1.21, BLAST+ v2.16.0, SyRI v1.8.2 and Python v3.11.

## Data Access

The six assembled MHC haplotype sequences generated in this study have been deposited in GenBank under accession numbers QB445440 (FLZ T), QB445441 (FLZ P), QB445442 (FAK T), QB445443 (FAK U), QB445444 (FMQ T) and QB445445 (FMQ P). The PacBio HiFi sequencing data have been submitted to the NCBI BioProject database (https://www.ncbi.nlm.nih.gov/bioproject/) under accession number **[PRJNA______]**.

## Acknowledgments

We thank Donald L. Sodora and the Yerkes National Primate Research Center for providing the sooty mangabey samples, and the team at Scisco Genetics, Inc. for continuing support and intellectual interactions. This work was supported in part by National Institutes of Health grant R24RR031463 and by the HLA Typing Core Resource of the Geraghty Laboratory at Fred Hutchinson Cancer Center. Scisco Genetics Inc. supported the effort of C.-W.P. and A.S.T.

## Author contributions

C.-W.P. and D.E.G. conceived the study and designed the analyses. C.-W.P. developed the computational workflows and performed the data capture, haplotype assembly and verification. A.S.T. executed the long-range sequencing workflow and contributed substantially to all technical aspects of this study. C.-W.P. and D.E.G. analyzed the sequence data, including all comparisons and annotations. D.E.G. supervised the study and acquired funding. All authors reviewed, edited and approved the manuscript.

