## Supplemental Tables and Figures for "Complete MHC Haplotypes Expand the Genomic Resource for Sooty Mangabey Immunogenetics"

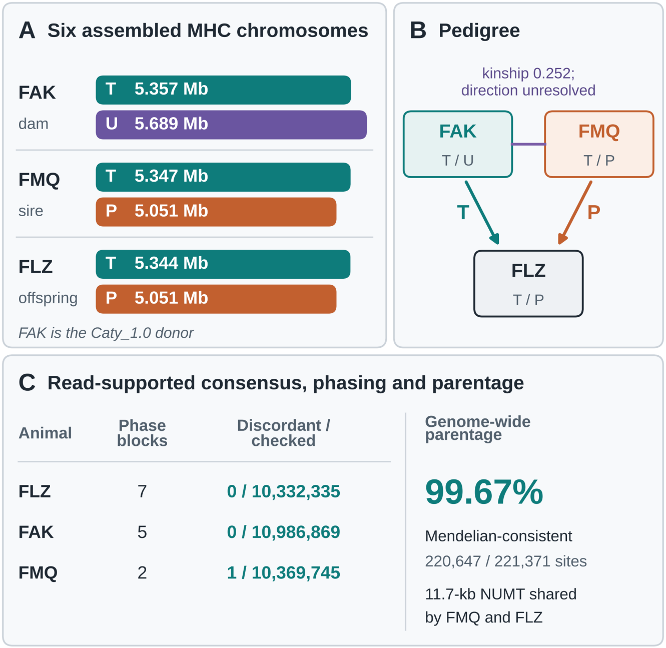


**Figure 1. Six independently reconstructed extended MHC chromosomes and familial validation.** (A) Two gap-free MHC sequences were assembled from each animal's own PacBio HiFi whole-genome reads. The six assemblies correspond to three inherited haplotype classes: FAK (T, U), FMQ (T, P) and FLZ (T, P). Bars are proportional to chromosome length; labels show final lengths rounded to 0.001 Mb (Table 1). (B) Pedigree and MHC transmission. FAK contributed T and FMQ contributed P to FLZ. FAK and FMQ themselves show a parent–offspring relationship (kinship 0.252), but its generational direction is unresolved by the available genomic data. (C) Read-confirmed phase blocks and read-based consensus checks (discordant/checked columns, summed across both MHC assemblies of each animal; not assembly-alignment mismatch counts), summarized by animal. Values and definitions are given in Table 1 and Supplementary Table S2.

These relationships matched the MHC inheritance assignments: FLZ inherited T from FAK and P from FMQ, and FMQ also carried T, identical by descent (Fig. 1A). The three resulting comparisons of independently assembled copies of the same chromosome (FLZ T with FAK T and with FMQ T, and FLZ P with FMQ P) led to 25 base corrections, 18 of them in FLZ T (Table 1). In the final assemblies, read-based consensus checks found one discordant column among 31.7 million checked (in FMQ T), and no assessed phase link was contradicted by the reads (Fig. 1C; Table 1).

### 3. Complete MHC haplotypes reveal structural and gene-content diversity

#### 3.1. Structural variation across the extended MHC

The value of complete MHC sequence information is illustrated by the differences among the three distinct familial haplotypes. Although the broad class I, class III, and class II organization was conserved, P, T and U differed markedly in length, local sequence divergence, and the arrangement of duplicated immune genes (Fig. 2). These differences define allele and gene-copy relationships that are difficult to determine

**Table 1.** The six independently assembled MHC sequences

| Animal | Haplotype | Inheritance | Length (bp) | Median depth (×) | Consensus QV[a] | Discordant columns / Mb checked | Bases corrected[b] | Phase blocks per animal[c] |
|---|---|---|---|---|---|---|---|---|
| FLZ | T | from FAK | 5,343,861 | 26 | ≥ 67.2 | 0 / 5.30 | 18 | 7 |
| | P | from FMQ | 5,050,641 | 26 | ≥ 67.0 | 0 / 5.03 | 2 | |
| FAK | T | to FLZ | 5,356,852 | 26 | ≥ 67.3 | 0 / 5.31 | 3 | 5 |
| | U | not transmitted | 5,688,913 | 25 | ≥ 67.5 | 0 / 5.68 | 0 | |
| FMQ | T | IBD with FAK T | 5,346,793 | 34 | 64.3 | 1 / 5.33 | 1 | 2 |
| | P | to FLZ | 5,050,589 | 35 | ≥ 67.0 | 0 / 5.04 | 1 | |

Each assembly is a single gap-free contig assembled from that animal's own PacBio HiFi reads. T, P and U are the three distinct haplotypes in the family; FMQ's T is identical by descent with FAK's T. GenBank accessions: FLZ T, QB445440; FLZ P, QB445441; FAK T, QB445442; FAK U, QB445443; FMQ T, QB445444; FMQ P, QB445445. No phase link was contradicted by HiFi reads. Region lengths, coverage detail, repeat content and gene counts for each assembly are given in Supplementary Table S2.

[a] Consensus QV = $-10 \log_{10}((\text{discordant} + 1) / \text{columns checked})$, over columns with ≥ 10 HiFi bases of quality ≥ 20; a column is discordant when ≥ 80% of reads support another base or an indel. "≥" marks the bound set by the number of columns checked when none was discordant.

[b] Single-base and short indel corrections made after comparing the independently assembled copies of T (FLZ, FAK, FMQ) and of P (FLZ, FMQ) and re-reading each difference in every carrier's HiFi reads. U, carried only by FAK, could not be checked this way.

[c] Blocks of consecutive heterozygous sites linked by HiFi reads carrying the assembled phase; blocks break only where the two haplotypes are identical over a stretch longer than the reads span, or at a weakly supported region (Supplementary Table S2).

**Table 2.** Curated MHC class I and class II genes of the three distinct haplotypes

| | P | T | U |
|---|---|---|---|
| **MHC class I** | | | |
| Genes | 46 | 47 | 57 |
| Coding | 16 | 19 | 24 |
| Official Ceat allele (identical CDS) | 6 | 7 | 12 |
| Identical over a partial IPD-MHC sequence[a] | 2 | 4 | 3 |
| New allele[b] | 8 | 8 | 9 |
| Pseudogenes | 30 | 28 | 33 |
| Null alleles with official names | 0 | 1 | 2 |
| Disrupted reading frame | 12 | 10 | 11 |
| Fragments | 18 | 17 | 20 |
| **MHC class II** | | | |
| Genes | 17 | 20 | 20 |
| Coding[c] | 11 | 11 | 11 |
| Pseudogenes[d] | 6 | 9 | 9 |
| **Annotation confidence (class I and II)** | | | |
| High | 25 | 27 | 30 |
| Medium | 38 | 40 | 47 |
| Low | 0 | 0 | 0 |
| **Independent support** | | | |
| Genes identical in the other assembled copies[e] | 63/63 | 67/67 | — |
| Coding bases contradicted by 2018 Illumina reads[f] | — | 0 | 0 |

P (FMQ hap2), T (FAK hap1) and U (FAK hap2) are the three distinct MHC haplotypes of the family. Every gene is listed in Supplementary Tables S3 (class I) and S4 (class II) and Supplementary Data S1. Official names follow IPD-MHC NHP release 3.17.0.0 (Maccari et al. 2020), which holds Ceat alleles of the class I loci A1, Aw1, Aw2, B, E, F and I only.

[a] The CDS contains the whole IPD-MHC sequence of the allele, which is itself partial.

[b] Including the three AG genes of each haplotype, a locus without Ceat entries in IPD-MHC (provisional names).

[c] IPD-MHC has no Ceat class II alleles; class II genes are named by locus.

[d] Including DPB2, a pseudogene in all three haplotypes (P, non-canonical splice site; T, start codon lost; U, intact reading frame but classified as a pseudogene locus, as is human HLA-DPB2), and, in U, a partial DRB6 copy (Fig. 4).

[e] Coding exons (the annotated gene span for fragments without a coding model) compared with the independently assembled copies of the same haplotype (T, FLZ and FMQ; P, FLZ); U is carried only by FAK.

[f] FAK only (T, U): coding bases at which FAK's whole-genome Illumina reads (Palesch et al. 2018) carry another base (31-mers absent from both FAK haplotypes).

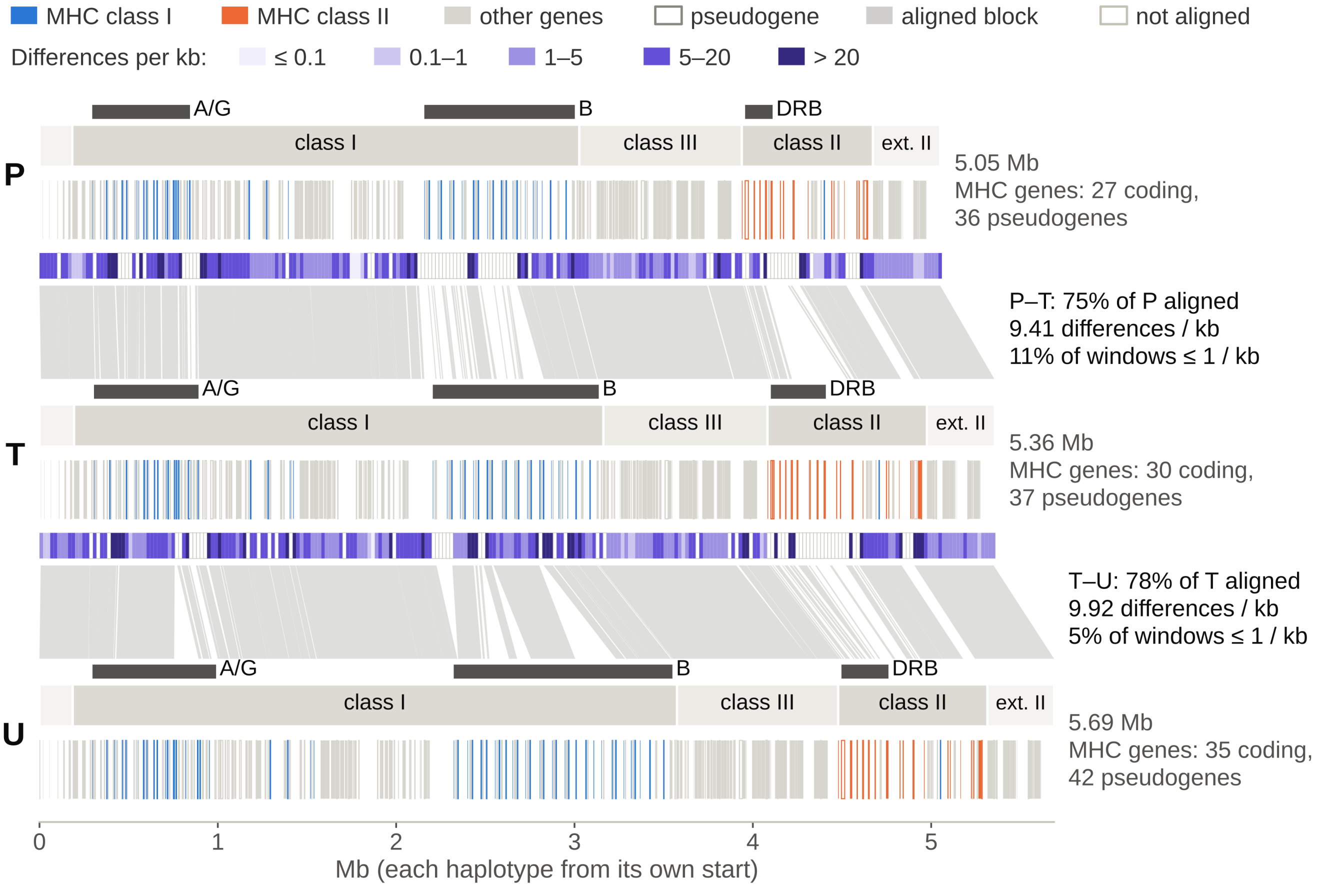


**Figure 2. The three distinct MHC haplotypes of the sooty mangabey family.** P (FMQ hap2; transmitted to FLZ), T (FAK hap1; transmitted to FLZ and also carried by FMQ), and U (FAK hap2; not transmitted) are each drawn from their own coordinate zero. Regional bars show extended class I, class I, class III, class II and extended class II; dark bars mark the A/G, B and DRB complexes. Gene tracks denote class I (blue), class II (orange), other genes (grey), and pseudogenes (hollow outlines). Grey ribbons connect aligned sequence blocks. Purple tracks show differences per kb in 20-kb windows of the upper haplotype in each comparison; hollow windows are not aligned. Coding-gene and pseudogene counts at right refer only to MHC class I and II loci.

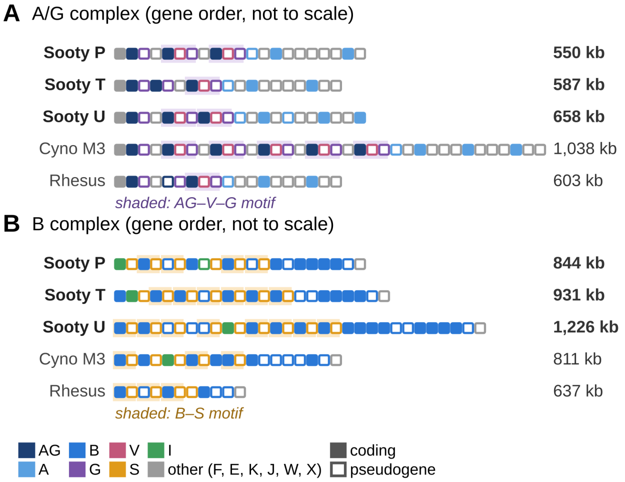


**Figure 3. Gene order in the MHC class I A/G and B complexes of sooty mangabey and macaque haplotypes.** (A) A/G and (B) B complexes of sooty mangabey haplotypes P, T and U, cynomolgus macaque M3 and rhesus macaque Mmul_10. Each square is one annotated class I gene or pseudogene model, in genomic order and not to scale; color gives the gene family (AG, A, B, G, V, S and I; grey, the other loci F, E, K, J, W and X), and filled and open squares are predicted coding genes and pseudogenes, respectively. Shading marks the AG–V–G gene-order motif in A and adjacent B–S pairs in B. Complex lengths are given at right. Complex boundaries and gene models are listed in Supplementary Table S1A and S1H; candidate repeated segments are given in Supplementary Table S1D.

with the replacement of its original first exon by an exon that arose in the retroviral LTR (Mayer et al. 1993).

The framework gene DRB9 was more complete than previously described. de Groot et al. (2024) described DRB9 as a truncated segment consisting of exon 2 and its flanking introns, but in all five macaque and sooty mangabey haplotypes DRB-like exons 1–5 were present in normal order (94–100% identical to the corresponding DRB exons); only human DRB9 had exons 1 and 2 alone. In a neighbour-joining tree of DRB exon 2 sequences (Supplementary Fig. S1B), DRB9 and DRB6 each formed a single clade comprising the human, macaque and sooty mangabey copies (bootstrap support 100% and 99%). The functional DRB genes and their pseudogene relatives intermingled across species, as expected for trans-species MHC lineages, and their closest IPD-MHC exon 2 sequences belonged to the DRB1*03, DRB1*04, DRB1*10, DRB5 and DRB*W lineages (Supplementary Fig. S1B). Because IPD-MHC holds no Ceat class II alleles, the sooty mangabey names DRB1 and DRB*W049 were taken from the projected annotation and do not always match the closest IPD-MHC lineage (for example, the closest exon 2 to T DRB1 is Mafa-DRB*W054 and that to T DRB*W049 is Mafa-DRB*W072); they should be regarded as provisional until official Ceat class II names are assigned.

Because T and P were each assembled independently in more than one animal, the inheritance of the DR configurations could be followed directly in the family. The two-cassette T configuration was present in FAK, FMQ and FLZ, the single-cassette P configuration in FMQ

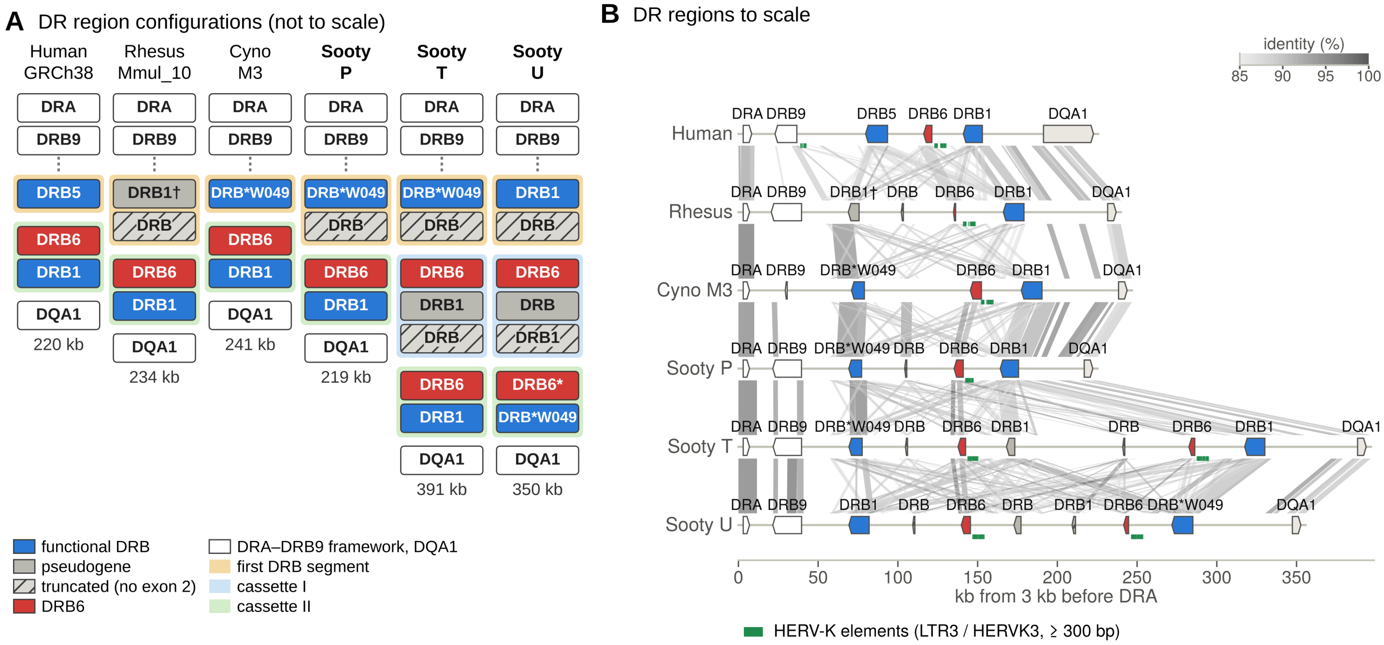


**Figure 4. Organization of the DR region in the sooty mangabey MHC haplotypes.** The DR region (DRA to DQA1) of haplotypes P, T and U is compared with human GRCh38 (DR51 haplotype), rhesus Mmul_10 and cynomolgus M3 (Methods). (A) Region configurations, not to scale. Each haplotype comprises the DRA–DRB9 framework, a non-coding spacer (dotted), a first DRB segment and one or two cassettes beginning with DRB6 (types I and II; de Groot et al. 2024). Blue, functional DRB genes; grey, pseudogenes; hatched, truncated genes (no exon 2); red, DRB6; white, DRA–DRB9 framework and DQA1. Lengths are those of the DR region. *Partial DRB6 copy (exons 1–3). †The first DRB1 of rhesus Mmul_10 is complete except for a 2-bp insertion in exon 2 that no IPD-MHC allele carries; it is shown as a pseudogene, as annotated, but the insertion may be an assembly error. (B) DR regions to scale, in kb from 3 kb before DRA; arrow points give the strand. Grey bands connect blastn matches of at least 85% identity over at least 1 kb between neighbouring tracks (darker, higher identity); bands consisting of more than 50% interspersed repeats on either side are omitted (358 of 732 shown). Green ticks, HERV-K elements (RepeatMasker LTR3 and HERVK3, ≥300 bp). The DRB6 copies and a neighbour-joining tree of DRB exon 2 sequences are shown in Supplementary Fig. S1.

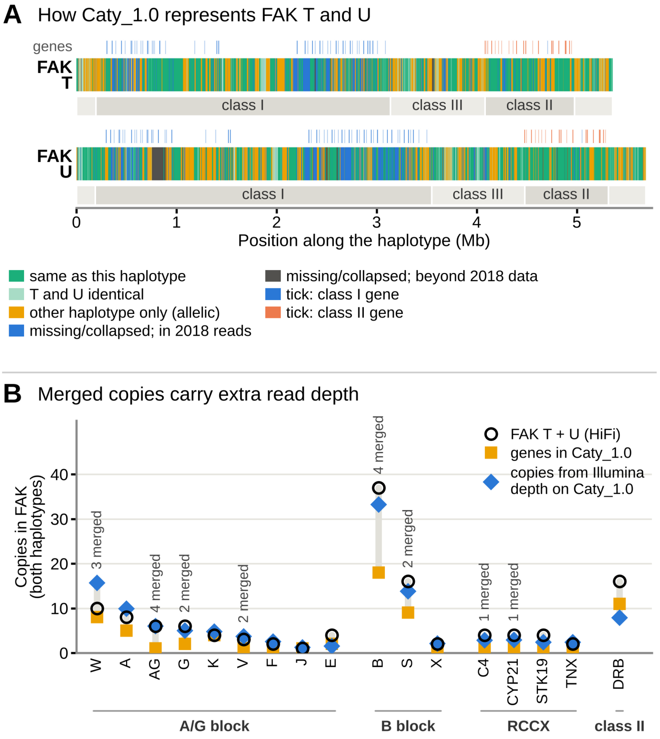


**Figure 5. Caty_1.0 representation of FAK T and U and information in the original Illumina data.** (A) Each maternal chromosome in 1-kb steps, classified by how Caty_1.0 represents it: as the same haplotype, as sequence identical in T and U, only as the other maternal allele (an allelic difference, expected in a haploid reference), or not separately, because the sequence is missing or collapsed into another copy. Missing or collapsed sequence is divided by whether copy-specific 31-mers were found in the sampled 2018 Illumina reads (Supplementary Fig. S3D). Ticks mark MHC class I (blue) and class II (orange) genes, and bars show the extended class I, class I, class III, class II and extended class II regions; category totals are given in Supplementary Table S7. (B) Gene copies per family in FAK T and U (HiFi), in Caty_1.0, and estimated from FAK's Illumina read depth on Caty_1.0; families whose copies are merged in Caty_1.0 carry extra read depth.

the single 5.36-Mb HiFi sequence of T (Supplementary Fig. S3E).

#### 5. Haplotype-resolved DNA methylation across the extended MHC

HiFi reads also carry CpG methylation (Ni et al. 2023), which we assigned to the two FLZ haplotypes and summarized over promoters (1 kb upstream to 0.5 kb downstream of the transcription start site). Promoter methylation was low in predicted coding genes and high in pseudogenes (Fig. 6): medians were 0.14 (IQR, 0.12–0.23) for 36 class I coding genes and 0.66 (IQR, 0.28–0.75) for 57 class I pseudogenes, and 0.34 (IQR, 0.28–0.46) for 22 class II coding genes and 0.80 (IQR, 0.78–0.83) for 16 class II pseudogenes. The distinction was not absolute: some B-region pseudogenes had low promoter methylation, and the coding class II genes DOB and DQA1 had intermediate values. Matched promoters on the two haplotypes were broadly concordant, with three of 280 pairs differing by at least 0.30 (Supplementary Fig. S5A); further summaries and per-gene tracks are given in Supplementary Figs. S5–S7.

### Discussion

The principal contribution of this study is an expanded, chromosome-resolved MHC genomic resource for sooty mangabey research. Complete sequences of three distinct MHC haplotypes, including both chromosomes of the animal used to generate Caty_1.0, establish the identity, physical order, and linkage of immune-gene copies that cannot always be inferred from the earlier reference. Because FAK was a founding female of a large colony lineage and carried a commonly observed MHC haplotype (Palesch et al. 2018), these sequences have particular potential value for interpreting inherited MHC variants in related research animals. Establishing the precise distribution of these extended haplotypes across the wider colony will require genotyping additional individuals, but the new sequences provide the reference framework for such analyses.

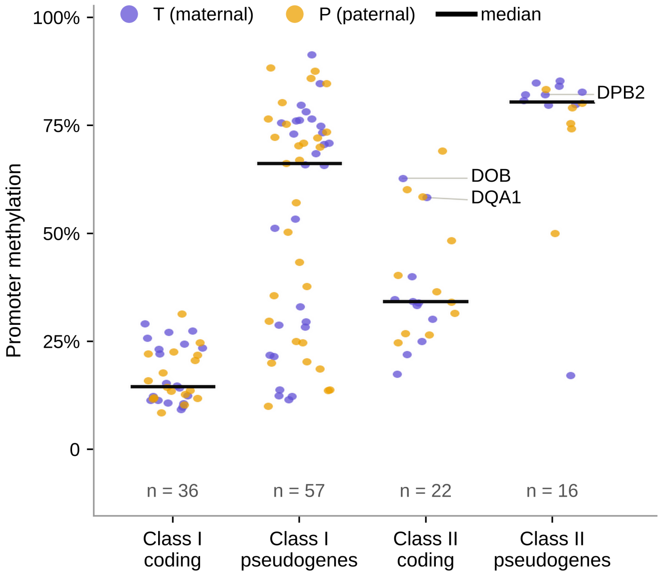


**Figure 6. Promoter methylation of predicted protein-coding MHC genes and pseudogenes.** Each dot represents one annotated gene on the maternal T (purple) or paternal P (orange) FLZ MHC haplotype; horizontal black bars indicate medians. Group sizes and medians are given in the text. DPB2, a pseudogene on all three haplotypes (Table 2; Supplementary Table S4), is labelled. Whole-blood methylation measurements are descriptive and do not independently establish transcriptional activity or functional status.

### Competing Interest Statement

D.E.G. is an employee of Fred Hutchinson Cancer Center and the owner of Scisco Genetics Inc. C.-W.P. and A.T. are employees of Fred Hutchinson Cancer Center and Scisco Genetics Inc.

### Acknowledgments

We thank Donald L. Sodora and the Yerkes National Primate Research Center for providing the sooty mangabey samples, and the team at Scisco Genetics, Inc. for continuing support and intellectual interactions. This work was supported in part by National Institutes of Health grant R24RR031463 and by the HLA Typing Core Resource of the Geraghty Laboratory at Fred Hutchinson Cancer Center. Scisco Genetics Inc. supported the effort of C.-W.P. and A.S.T.

Author contributions: C.-W.P. and D.E.G. conceived the study and designed the analyses. C.-W.P. developed the computational workflows and performed the data capture, haplotype assembly and verification. A.S.T. executed the long-range sequencing workflow and contributed substantially to all technical aspects of this study. C.-W.P. and

D.E.G. analyzed the sequence data, including all comparisons and annotations. D.E.G. supervised the study and acquired funding. All authors reviewed, edited and approved the manuscript.
